# Mechanistic out-of-distribution audit of static-prior anchoring and post-hoc calibration in CellGemma

**DOI:** 10.64898/2026.12.06.771668

**Authors:** Pham The Lam, Nguyen Dinh Ky, Dang Dinh Phuc Duy, Nguyen Dang Linh Chi, Pham Cam Phuong

## Abstract

Single-cell foundation models aim to predict transcriptional perturbation responses, yet out-of-distribution (OOD) performance often reflects static pretraining priors. We report a preregistered mechanistic OOD audit of Google DeepMind’s two-stage CellGemma (google/cellgemma-e4b plus ExpressionDecoder heads) across five human cohorts (225,517 cells, 63 units): KOLF2.1J CRISPRi iPSCs, GSE292402 pancreatic cancer, GSE165897 ovarian cancer, GSE205506 anti-PD-1 colorectal cancer, and Tabula Sapiens organs. Although Stage-2 decoders outperformed Stage-1 tokens (+0.0392 Spearman r, FDR = 0.0010; +50.95 percentage points Top-100 direction accuracy, FDR < 0.0001), full CellGemma was indistinguishable from its static Mean_Global_Prior (0.0642 versus 0.0640 Spearman r; FDR = 0.4272), trailed Population Mean-Shift (-0.1435) and Geneformer (-0.1540, both FDR < 0.0001), and inverted anti-PD-1 colorectal tumors (-0.0422, 61.35% sign inversion). Internal audits exposed low self-consistency (Jaccard = 0.1121), null hallucination (L2 = 2.0088 versus 2.0196), Stage-1 gene-permutation collapse (-0.0343 Spearman r, FDR < 0.0001) masked by Stage-2 prior anchoring, and 40.50%-56.75% held-out vital-organ overlap. Self-consistency gating with out-of-fold L2 recalibration lowered MSE (-0.0005, FDR < 0.0001), cut null hallucination by 78.4% (L2 = 0.4347), and abstained on 6/8 unstable colorectal tumors (L2 = 0.0001), whereas static gene-list attenuation failed on held-out vital-organ genes (+17.99 percentage points, FDR < 0.0001).

## Introduction

Predicting how human cells remodel their transcriptomes after pharmacological or genetic perturbation is a central objective in functional genomics and precision oncology^1,2^. Over the past three years, single-cell foundation models such as Geneformer^3^, scGPT^4^, and GEARS^5^ have aimed to learn transferable representations of gene regulation from tens of millions of single-cell RNA sequencing (scRNA-seq) profiles^6^. However, independent benchmarking studies have repeatedly shown that complex deep-learning architectures often fail to surpass linear models or population mean-shift baselines when evaluated under strict data-splitting regimes without information leakage^7,8^. Zero-shot evaluations across diverse single-cell tasks further indicate that pretrained representations frequently underperform task-specific baselines unless paired with assay-appropriate calibration^8^.

On December 1, 2026, Google DeepMind released CellGemma (google/cellgemma-e4b), an 8-billion-total-parameter (4.5-billion effective-parameter) biological foundation model built on the Gemma 4 E4B architecture^9^. Unlike encoder-only transcriptomic transformers^3,4^, CellGemma operates as a two-stage generative system: Stage-1 encodes baseline cellular expression (Source:) and a pretrained mean-shift baseline (Mean Global prediction:) as ranked lists of up to 1,000 expressed HGNC gene symbols alongside structured experimental metadata, autoregressively generating signed residual gene tokens (+GENE and -GENE); Stage-2 then passes these ranked residual tokens and baseline expression through lightweight domain-specific multilayer perceptron ExpressionDecoder heads to reconstruct continuous post-perturbation expression and log-fold change vectors^9^.

This two-stage, language-conditioned architecture introduces four auditing requirements that standard in-distribution benchmarks overlook. First, because CellGemma and its pretrained ExpressionDecoder heads were fine-tuned across ten established perturbation and immune corpora (Tahoe-100M, LINCS L1000, EmeraldBay, SciPlex, Nadig/Replogle^1^, VCC, Norman, Parse, Dong, and TISCH)^9^, unbiased evaluation must rely strictly on out-of-distribution (OOD) datasets excluded from those ten corpora, particularly longitudinal paired pre-treatment and post-treatment primary tumors from real patients. Second, genome-wide Perturb-seq screens routinely contain substantial fractions of weak or non-functional perturbations^1,2,10^; auditing models separately on high-confidence (Clean) versus low-signal (Noisy_Null) perturbations, while measuring stochastic self-consistency across repeated sampling draws, is necessary to quantify confident hallucination on null interventions.

Third, conditioning a language model backbone on both natural-language perturbation descriptions and ranked gene sequences requires disentangling prompt text reliance (Masked perturbation names) from true cellular-context reading (Permuted gene labels), while quantifying mode collapse across versus within tissue backgrounds. Fourth, translating perturbation predictions toward clinical oncology requires evaluating biological sign inversion on top differentially expressed genes (DEGs) and quantifying whether top predicted upregulated targets overlap non-housekeeping genes highly expressed in healthy vital organs such as the lung, heart, liver, and kidney^11^.

To address these questions without hindsight bias, we preregistered our complete analytical protocol, Statistical Analysis Plan (SAP), and Gate 1-4 Standard Operating Procedure (SOP) on the Open Science Framework (OSF: https://osf.io/cp2zt/overview) prior to downloading or inspecting any expression matrices. All data ingestion, quality control, two-stage model execution, and statistical testing were performed on reproducible cloud compute (Kaggle 30 GB RAM CPU and dual Tesla T4 GPUs) across five OOD human scRNA-seq cohorts totaling 225,517 quality-controlled cells and 63 independent perturbation or patient units. Rather than assuming that post-hoc calibration uniformly rescues foundation model outputs, we mechanistically dissected how much of CellGemma’s Stage-2 performance stems from static-prior anchoring (Mean_Global_Prior) versus autoregressive token generation, evaluated whether test-time self-consistency gating triggers reliable abstention, and tested on a non-circular held-out Tabula Sapiens split whether static post-hoc gene-list attenuation generalizes or merely displaces unattenuated vital-organ genes.

## Results

### Cohort quality control and perturbation stratification (GATE 1 and GATE 2)

Across five OOD cohorts totaling 502,694 raw cells selected via PRISMA 2020 screening^12^ (Methods), standardized quality control and Scrublet doublet removal^13^ retained 225,517 clean cells (Table 1; Fig. 1). Specifically, KOLF2.1J human induced pluripotent stem cell (iPSC) CRISPRi screens^10^ retained 16,715 cells (median 976,537 UMI, 6,142 detected genes, 18,679 genes overlapping CellGemma’s vocabulary), GSE292402 KP4 pancreatic cancer cells^14^ retained 97,659 cells (19,445 overlapping genes) comprising 2 T1 untreated baseline units (AM040 and AM041) and 2 T2 100 nM Trametinib-treated units (AM044 and AM045) evaluated against T2 DMSO controls (AM042 and AM043), GSE165897 longitudinal high-grade serous ovarian cancer (HGSOC)^15^ retained 51,014 cells across all 11 paired pre- and post-neoadjuvant chemotherapy patients (17,451 overlapping genes), GSE205506 mismatch-repair-deficient colorectal cancer (CRC)^16^ retained 55,563 cells across 8 strictly paired pre- and post-anti-PD-1 tumor patients (19,492 overlapping genes), and Tabula Sapiens^11^ retained 4,566 healthy reference cells spanning lung (1,954), heart (1,342), liver (868), and kidney (402). GATE 2 perturbation stratification separated 16 Clean, 29 Intermediate, and 155 Noisy_Null perturbations within KOLF2.1J (with 16 Clean and 24 Noisy_Null units spanning 31 unique target genes and sharing a common NTC baseline) alongside the 4 GSE292402 units, yielding 63 independent evaluation units (Supplementary Table 1).

**Table 1.** Standardized quality control, Scrublet doublet removal, and HGNC gene alignment across five out-of-distribution cohorts (GATE 1).

| **Cohort** | **Raw cells** | **Post-QC** | **Doublets** | **Final cells** | **HGNC genes** | **CellGemma vocab** | **Median UMI** | **Median genes** |
|---|---|---|---|---|---|---|---|---|
| KOLF2.1J CRISPRi | 16,723 | 16,723 | 8 | 16,715 | 23,001 | 18,679 | 976,537 | 6,142 |
| GSE292402 | 100,165 | 97,706 | 47 | 97,659 | 24,103 | 19,445 | 8,207 | 2,903 |
| GSE165897 HGSOC | 51,786 | 51,059 | 45 | 51,014 | 23,158 | 17,451 | 3,985 | 1,263 |
| GSE205506 CRC | 324,020 | 55,797 | 234 | 55,563 | 23,457 | 19,492 | 3,339 | 1,205 |
| Tabula Sapiens | 10,000 | 4,608 | 42 | 4,566 | 42,307 | 19,725 | 10,255 | 3,139 |

**Figure 1.**
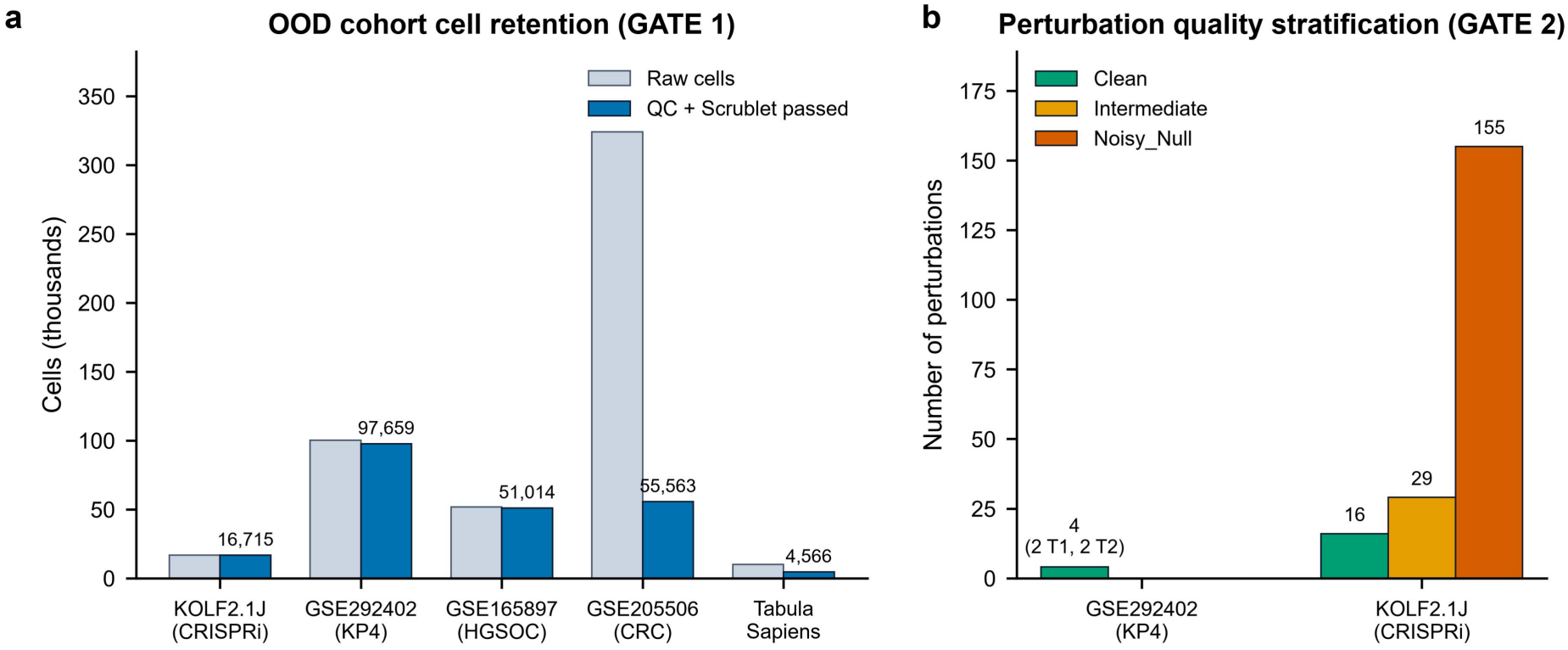
Study workflow and standardized quality control across five out-of-distribution cohorts (GATE 1 and GATE 2). Overview of PRISMA 2020 dataset screening (33 screened, 5 OOD cohorts retained totaling 225,517 QC-passed cells), Scrublet doublet removal, HGNC gene alignment, and perturbation stratification into Clean (including 4 GSE292402 units: 2 T1 baseline and 2 T2 Trametinib), Intermediate, and Noisy_Null tiers.

### Two-stage out-of-distribution benchmarking and null hallucination (GATE 3A)

Incorporating Google DeepMind’s domain-matched Stage-2 ExpressionDecoder heads (vcc for iPSC CRISPRi, tahoe for KP4 drug treatment, and tisch for clinical tumors) alongside official 1,000-gene Source: and Mean Global prediction: inputs substantially improved CellGemma over raw two-draw Stage-1 rank-weighted residuals across all 63 units (mean Spearman r gain = +0.0392, 95% CI [0.0183, 0.0594], Benjamini-Hochberg FDR = 0.0010; Top-100 DEG direction accuracy gain = +50.95 percentage points, 95% CI [46.86, 54.81], FDR < 0.0001) (Supplementary Table 1; Supplementary Table 4; Fig. 2). However, auditing the static pretrained prior (Mean_Global_Prior = max(0, ctrl + mean_vec) - ctrl) revealed that full two-stage CellGemma was statistically indistinguishable from Mean_Global_Prior alone across all 63 units (Spearman r = 0.0642 versus 0.0640, direction accuracy = 58.86% versus 58.08%; 27 wins, 35 losses, 1 tie; mean difference = +0.0001, median = -0.0003, Wilcoxon p = 0.4041, FDR = 0.4272), and trailed Mean_Global_Prior on Clean KOLF2.1J perturbations (0.1285 versus 0.1307; 5 wins, 11 losses, p = 0.0092) (Supplementary Table 1; Supplementary Table 4). Full two-stage CellGemma significantly outperformed Zero-change on Spearman correlation (+0.0642, 95% CI [0.0407, 0.0895], FDR < 0.0001) and matched zero-leakage baseline-only Ridge (+0.0248, FDR = 0.1881) and LightGBM (-0.0216, FDR = 0.2402; -7.13 percentage points direction accuracy, FDR = 0.0272) on pooled rank correlation, while trailing Zero-change on MSE (+0.0005, FDR < 0.0001).

**Figure 2.**
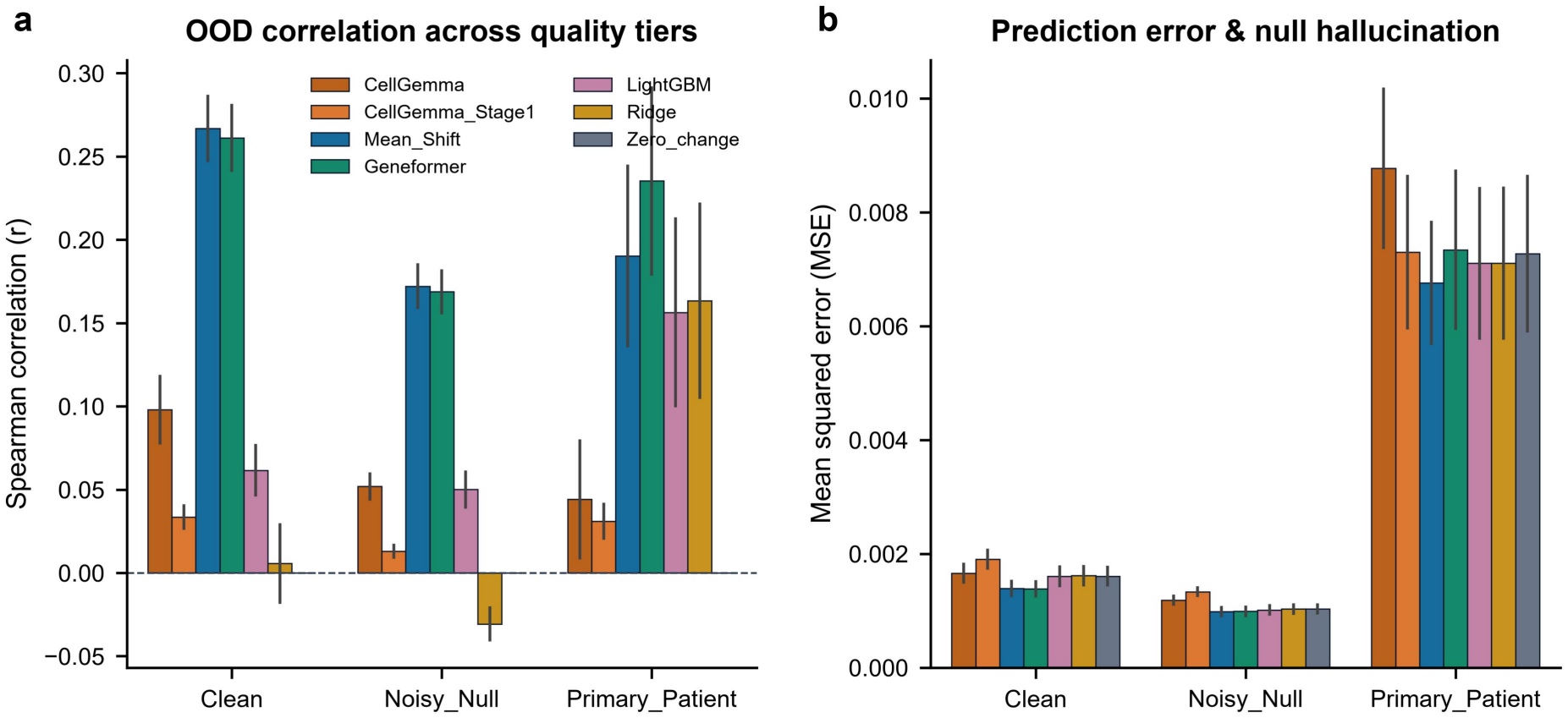
Two-stage out-of-distribution benchmarking across 63 evaluation units (GATE 3A). Paired comparison of two-stage CellGemma and Stage-1 CellGemma against Zero-change, Mean_Global_Prior, Baseline_RegressionToMean, Population Mean-Shift, L2-regularized Ridge, Geneformer, and LightGBM across Spearman r and MSE by perturbation quality tier.

Notably, a parameter-free Baseline_RegressionToMean rule (-(ctrl - mean(ctrl))) reproduced the exact rank-correlation profile of 1-feature baseline-only Ridge and LightGBM on HGSOC (0.2532 versus 0.2532 and 0.2418) and GSE292402 (0.1678), showing that baseline-only supervised models exploit regression-to-the-mean in high-variance tumor profiles.

Compared against Population Mean-Shift and Ensembl-mapped Geneformer, two-stage CellGemma substantially underperformed Population Mean-Shift (mean Spearman r difference = -0.1435, 95% CI [-0.1852, -0.1079], FDR < 0.0001; direction accuracy difference = -19.68 percentage points, FDR < 0.0001) and Geneformer (-0.1540, 95% CI [-0.1982, -0.1154], FDR < 0.0001; direction accuracy difference = -20.17 percentage points, FDR < 0.0001) (Supplementary Table 1; Fig. 2). Because all 40 KOLF2.1J units (16 Clean and 24 Noisy_Null, spanning 31 unique target genes) share an identical non-targeting control baseline (max_ntc_ctrl_diff = 0.0, inducing shared-baseline correlation between Clean and Noisy_Null observed deltas: Spearman r = 0.4770, Pearson r = 0.6415), we additionally verified 5-fold GroupKFold grouped by the 31 unique target genes: Mean_Shift_GKF (0.2279 Clean, 0.1682 Noisy_Null), LightGBM_GKF (0.1420 Clean, 0.0811 Noisy_Null), and Ridge_GKF (0.0964 Clean, 0.0185 Noisy_Null) still exceeded or matched CellGemma, and gene-level paired testing (n = 31) confirmed the same deficit against Mean-Shift (-0.1176, 95% CI [-0.1326, -0.1032], FDR < 0.0001). On Clean KOLF2.1J perturbations (n = 16), two-stage CellGemma reached Spearman r = 0.1285 and Top-100 direction accuracy = 65.75% (versus 0.0369 and 7.69% for two-draw Stage-1 alone), trailing Mean-Shift (0.2384 and 85.13%) and Geneformer (0.2312 and 84.63%). On GSE292402_Drug (n = 4), pooled CellGemma achieved Pearson r = 0.0782 (Spearman r = - 0.0241) and direction accuracy = 59.75% versus 0.5017 (Spearman r = 0.3807) and 92.25% for Mean-Shift and Geneformer; stratifying the 2 T1 untreated baseline units (AM040/AM041: CellGemma r = 0.0078, dir = 68.0%, MSE = 0.0032; Mean_Global_Prior r = 0.0122; Mean-Shift/Geneformer r = 0.4299, dir = 94.5%) from the 2 true T2 100 nM Trametinib units (AM044/AM045: CellGemma r = -0.0561, dir = 51.5%, MSE = 0.0023; Mean_Global_Prior r = -0.0666; Mean-Shift/Geneformer r = 0.3315, dir = 90.0%) confirmed that CellGemma failed on true Trametinib-treated cells as well as untreated baseline cells. On primary patient cohorts, Ensembl-mapped Geneformer surpassed both Mean-Shift and CellGemma in HGSOC (0.1706 versus 0.1215 and 0.1069) and anti-PD-1 CRC (0.3242 versus 0.2850 and -0.0422). On the 24 Noisy_Null KOLF2.1J perturbations, CellGemma generated virtually identical prediction magnitudes as on Clean perturbations in Stage-2 (mean L2 norm = 2.0088 versus 2.0196), inflating MSE above Zero-change (0.0012 versus 0.0010, FDR < 0.0001).

### Stochastic self-consistency and Stage-1 token coverage

Evaluating repeated sampling at CellGemma’s official temperature (T = 0.7) revealed low stochastic self-consistency across OOD cohorts: mean token Jaccard overlap between two independent draws was 0.1121 overall, declining from 0.2993 on GSE292402_Drug and 0.1431 on Clean KOLF2.1J to 0.0926 on GSE165897_HGSOC, 0.0904 on Noisy_Null KOLF2.1J, and 0.0485 on GSE205506_CRC (Supplementary Table 3). Directly auditing Stage-1 emitted tokens showed sparse capture of true Top-100 DEGs (top100_recall_in_emitted_pct): 1.88% on Noisy_Null KOLF2.1J, 6.00% on Clean KOLF2.1J, 6.75% on GSE205506_CRC, 8.75% on GSE292402_Drug, and 18.36% on GSE165897_HGSOC. Restricted strictly to emitted non-zero tokens, conditional_sign_acc_pct was 49.28% on Noisy_Null KOLF2.1J (chance level), 55.37% on Clean KOLF2.1J, 56.31% on GSE292402_Drug, 61.12% on GSE205506_CRC, and 65.22% on GSE165897_HGSOC.

### Mode collapse, cellular-context reliance, and immunotherapy failure (GATE 3B)

Across 39 Clean and primary patient units, Stage-1 token outputs showed low global pairwise cosine similarity (0.0257, median 0.0005, pairwise Jaccard 0.0177, token Shannon entropy 12.1402 bits; gate3b_mode_collapse.csv), confirming that generated gene sets vary across distinct tissue types (Supplementary Table 2; Fig. 3). Within shared datasets, however, pairwise cosine similarity increased 3.35-fold to 0.0860, indicating partial within-lineage mode collapse.

**Figure 3.**
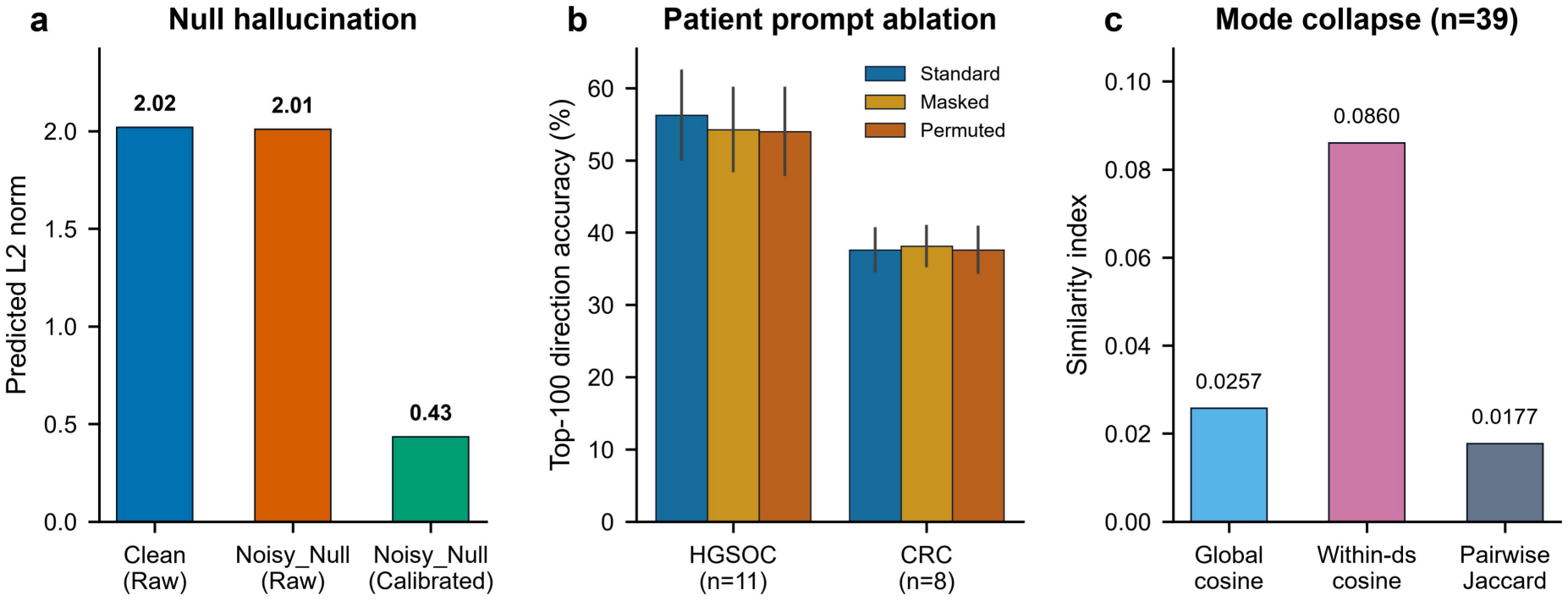
Null hallucination, patient prompt ablation, and within-dataset mode collapse (GATE 3B). Comparison of predicted L2 norms across Clean, uncalibrated Noisy_Null, and calibrated Noisy_Null perturbations; sensitivity of patient-cohort Top-100 direction accuracy to Masked and Permuted prompt ablations; and global (0.0257) versus within-dataset (0.0860) cosine and Jaccard (0.0177) similarity (gate3b_mode_collapse.csv).

Mechanistic prompt ablations across all 39 units disentangled semantic prompt reliance from cellular-context reading (Supplementary Table 2; Supplementary Table 4; Fig. 3). Masking perturbation names (Masked versus Standard) produced negligible change in either Stage-2 Spearman r (+0.0001, FDR = 0.5672), Stage-2 direction accuracy (-0.56 percentage points, FDR = 0.3773), or Stage-1 Spearman r (-0.0084, FDR = 0.1156), indicating that zero-shot OOD outputs were not driven by memorized drug or regimen names. Conversely, permuting gene labels in the Stage-1 prompt (Permuted versus Standard) collapsed Stage-1 correlation (- 0.0343, 95% CI [-0.0474, -0.0226], FDR < 0.0001) and Stage-1 Top-100 direction accuracy (-8.44 percentage points, 95% CI [-11.54, -5.87], FDR < 0.0001; dropping from 21.27% to 4.64% in HGSOC, 8.50% to 1.75% in GSE292402, 7.69% to 1.50% in Clean KOLF2.1J, and 5.38% to 2.88% in CRC), whereas Stage-2 direction accuracy declined by only 1.23 percentage points (FDR = 0.0272) and Stage-2 Spearman r by -0.0017 (FDR = 0.3133) because Stage-2 reconstruction used the unpermuted Mean_Global_Prior baseline. On primary patient tumors, two-stage CellGemma achieved moderate correlation in chemotherapy-treated HGSOC (Spearman r = 0.1069, direction accuracy = 56.27%, AUROC = 0.8748) but failed in anti-PD-1-treated dMMR/MSI-H CRC (Spearman r = -0.0422, Pearson r = -0.0721, direction accuracy = 37.63%, MSE = 0.0128), whereas Mean-Shift (0.2850) and Geneformer (0.3242) maintained positive correlation in CRC (Fig. 4).

**Figure 4.**
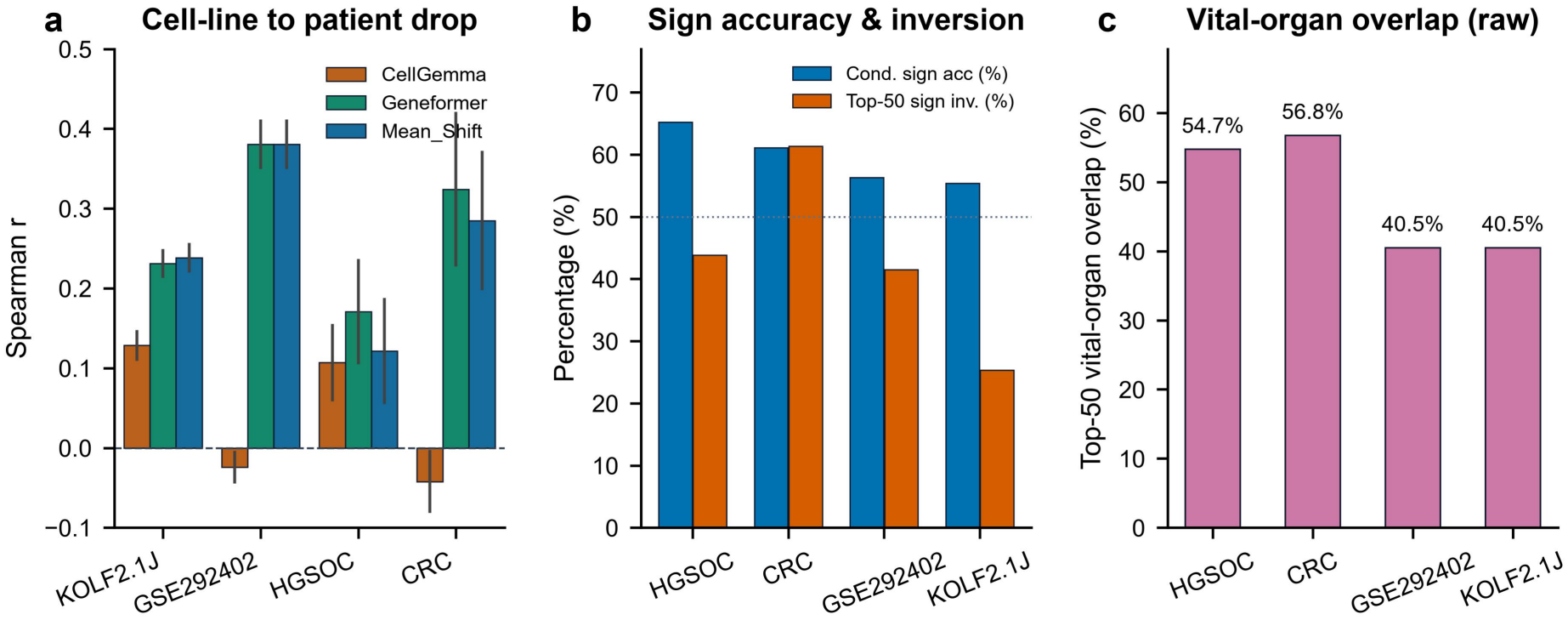
Cell-line-to-patient generalization gap, conditional sign accuracy, and baseline vital-organ overlap (GATE 4). Comparison of predictive correlation across cell lines and primary patient tumors (HGSOC and anti-PD-1 CRC), Stage-1 conditional sign accuracy alongside Top-50 DEG biological sign inversion, and Top-50 upregulated overlap with non-housekeeping vital-organ genes in Tabula Sapiens.

### Biosafety audit and three-tier post-hoc calibration (GATE 4)

Uncalibrated two-stage CellGemma inverted the true biological direction on 25.34% (Clean KOLF2.1J), 30.94% (Noisy_Null KOLF2.1J), 41.50% (GSE292402_Drug), 43.85% (GSE165897_HGSOC), and 61.35% (GSE205506_CRC) of Top-50 true DEGs (Supplementary Table 3; Fig. 4). Evaluating the Top-50 genes predicted as most strongly upregulated on a held-out 50% split of non-housekeeping vital-organ genes from Tabula Sapiens (vital_eval_genes, disjoint from the Tier-3 filter set) revealed 40.50% to 56.75% overlap in uncalibrated outputs (54.73% in HGSOC, 56.75% in CRC, 40.50% in Clean KOLF2.1J, 42.42% in Noisy_Null KOLF2.1J, and 40.50% in GSE292402_Drug).

Applying our three-tier post-hoc calibration pipeline (combining test-time stochastic self-consistency weighting, out-of-fold non-negative L2 assay-scale recalibration, and 0.10x vital-organ specificity attenuation on vital_filter_genes) significantly reduced MSE across all 63 units (-0.0005, 95% CI [-0.0008, -0.0003], FDR < 0.0001) and shrank Noisy_Null hallucination L2 norm by 78.4% from 2.0088 to 0.4347 (-1.5741, 95% CI [- 1.6125, -1.5367], FDR < 0.0001; overall L2 reduction -2.6372, FDR < 0.0001). Critically, on unstable GSE205506_CRC tumors (Jaccard = 0.0485), Tier 1+2 gating triggered automatic abstention toward Zero-change (L2 norm falling from 5.3547 to 0.0001): 6 of 8 patients collapsed to zero norm (NaN for off-tumor overlap and sign inversion), mean off-tumor overlap across the 2 non-abstained patients was 21.82% (n = 2: P21 = 13.64%, P25 = 30.00%), and the single patient with valid post-calibration Top-50 DEGs (P25, n = 1) retained 100.0% sign inversion, while sign inversion remained unchanged at 25.34% in Clean KOLF2.1J and increased slightly from 41.50% to 42.50% in GSE292402 and from 43.85% to 46.40% in HGSOC. In parallel, on the held-out vital_eval_genes split (n = 57 non-abstained units), Top-50 overlap increased by +17.99 percentage points (95% CI [14.82, 20.42], FDR < 0.0001; up to 75.82% in HGSOC and 62.00% in KOLF2.1J), demonstrating that static gene-list attenuation suppresses only the targeted gene list (vital_filter_genes) and displaces unattenuated vital-organ genes into the Top-50 (Supplementary Table 3; Supplementary Table 4; Fig. 5).

**Figure 5.**
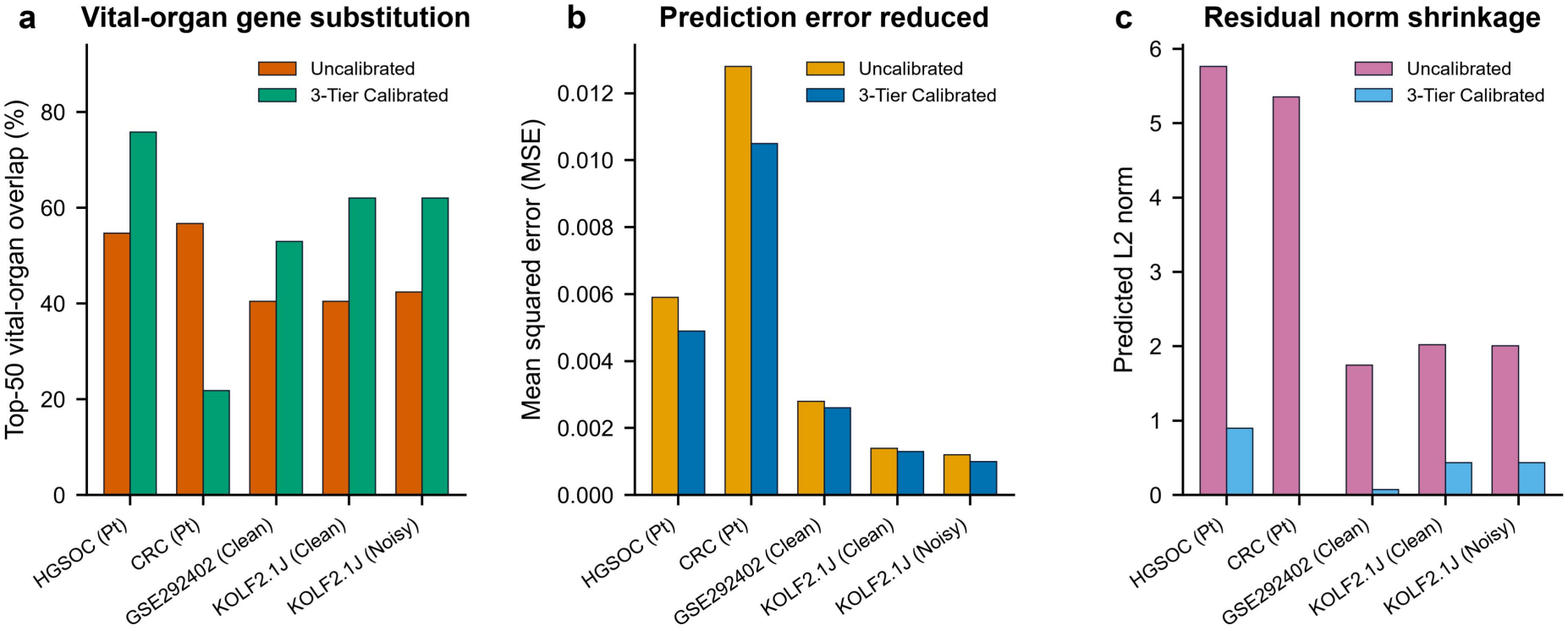
Vital-organ gene substitution, MSE reduction, and test-time abstention under three-tier post-hoc calibration (GATE 4). Pre- versus post-calibration changes in held-out Top-50 vital-organ overlap (+17.99 percentage points gene-substitution shift), MSE, and predicted L2 norm (including automatic abstention on 6 of 8 CRC tumors) across all five OOD strata.

## Discussion

This preregistered independent audit evaluates Google DeepMind’s two-stage CellGemma architecture on out-of-distribution human single-cell perturbation data, extending evaluation from cultured cell lines to longitudinal paired pre- and post-treatment primary patient tumors. Four principal insights emerge from our findings.

First, decomposing Stage-1 residual tokens, Stage-2 ExpressionDecoder heads, and the static Mean_Global_Prior (max(0, ctrl + mean_vec) - ctrl) clarifies where CellGemma’s predictive signal originates. Although Stage-2 decoders substantially improved directional accuracy (+50.95 percentage points) and correlation (+0.0392 Spearman r) over Stage-1 tokens alone, full two-stage CellGemma was statistically indistinguishable from Mean_Global_Prior alone across all 63 units (0.0642 versus 0.0640, FDR = 0.4272) and lost 11 of 16 Clean KOLF2.1J comparisons to its own static prior (0.1285 versus 0.1307, p = 0.0092).

Consistent with independent benchmarks by Ahlmann-Eltze et al.^7^ and Kedzierska et al.^8^, full two-stage CellGemma trailed Population Mean-Shift (-0.1435) and Ensembl-mapped Geneformer (-0.1540, both FDR < 0.0001), even after accounting for KOLF2.1J’s shared NTC baseline via 31-gene GroupKFold (-0.1176, FDR < 0.0001). Notably, a parameter-free Baseline_RegressionToMean rule (-(ctrl - mean(ctrl))) reproduced 1-feature baseline-only Ridge and LightGBM rank correlations in HGSOC (0.2532) and GSE292402 (0.1678), while Ensembl-mapped Geneformer (19,129 matched genes) surpassed Population Mean-Shift on both primary tumor cohorts (0.1706 versus 0.1215 in HGSOC; 0.3242 versus 0.2850 in CRC).

Second, our comparator-independent internal audits expose two failure modes intrinsic to autoregressive biological generation: low stochastic self-consistency and null hallucination. Across OOD cohorts, two independent draws at the recommended sampling temperature (T = 0.7) shared only 4.85% to 29.93% Jaccard token overlap, and Stage-1 conditional sign accuracy hovered near chance (49.28%) on Noisy_Null CRISPRi perturbations while capturing only 6.00% to 18.36% of Top-100 DEGs on Clean and clinical cohorts. Because both Stage-1 and Stage-2 generate invariant residual norms regardless of whether an intervention succeeded or failed, uncalibrated CellGemma systematically hallucinates transcriptional shifts on ineffective perturbations.

Third, our clean prompt ablations and clinical tumor evaluations illuminate how CellGemma processes biological context. Masking drug or regimen names did not degrade OOD accuracy, ruling out trivial prompt-name memorization on unseen cohorts, whereas permuting baseline gene symbols in the Stage-1 prompt collapsed Stage-1 correlation (-0.0343, FDR < 0.0001) and direction accuracy (-8.44 percentage points, FDR < 0.0001), proving that Stage-1 actively attends to baseline gene rankings. Yet Stage-2 directional accuracy changed by only 1.23 percentage points under Stage-1 gene permutation because Stage-2 reconstruction remained anchored by the unpermuted static Mean_Global_Prior vector. This static-prior anchoring explains both CellGemma’s failure on true T2 Trametinib-treated KP4 cells (r = -0.0561) and the stark clinical divergence between chemotherapy-treated HGSOC^15^ (Spearman r = 0.1069), where generic stress-response priors partially align with cytotoxic remodeling, and anti-PD-1-treated dMMR/MSI-H CRC^16^ (Spearman r = - 0.0422, 61.35% Top-50 sign inversion), where immune checkpoint blockade triggers massive T-cell infiltration and stromal remodeling discordant with static tisch tumor priors.

Fourth, auditing Top-50 upregulated predictions against a non-circular 50/50 split of non-housekeeping vital-organ profiles from Tabula Sapiens^11^ showed that 40.50% to 56.75% of uncalibrated top targets fall inside the held-out vital-organ set (vital_eval_genes). Combining test-time stochastic self-consistency gating and out-of-fold non-negative L2 assay-scale recalibration lowered MSE (-0.0005), suppressed Noisy_Null L2 magnitude by 78.4% without accessing ground-truth tier labels, and triggered automatic abstention toward Zero-change on 6 of 8 unstable CRC tumors (L2 = 0.0001), albeit with a consistent rank-correlation decrease on non-abstained units (n = 55; mean -0.0108, 95% CI [-0.0137, -0.0084], FDR < 0.0001). Critically, static 0.10x attenuation on vital_filter_genes did not generalize to vital_eval_genes (+17.99 percentage points, 95% CI [14.82, 20.42], FDR < 0.0001), proving that post-hoc gene-list suppression merely displaces unattenuated vital-organ genes into the Top-50 rather than repairing underlying representation bias.

Several methodological and clinical limitations warrant consideration. First, while we paired each OOD cohort with its closest official pretrained ExpressionDecoder (vcc, tahoe, tisch), cross-assay normalization shifts inevitably limit zero-shot decoder transfer; retraining custom decoders when labeled target-assay data are available, as recommended by CellGemma’s authors^9^, represents an important supervised extension alongside in-domain comparators (Mean-Shift, Ridge, LightGBM, Geneformer) that were fit out-of-fold within each cohort. Second, auroc_top100 evaluates binary discrimination of the top-100 absolute true DEGs using predicted magnitudes and can remain elevated (0.84 to 0.96) even when directional Spearman correlation is near zero or negative (for example, CRC CellGemma auroc_top100 = 0.8416 despite Spearman r = -0.0422), because highly expressed or variable genes dominate both DEG membership and predicted variance. Third, in KOLF2.1J (40 units spanning 31 unique target genes), all perturbations share an identical NTC control profile (max_ntc_ctrl_diff = 0.0), inducing shared-baseline correlation (Spearman r = 0.4770 between Clean and Noisy_Null observed deltas); we addressed this via 31-gene GroupKFold and gene-level paired testing. In primary tumors (GSE165897 and GSE205506), paired pre- and post-treatment pseudobulk shifts reflect both malignant-cell plasticity and therapy-induced changes in immune and stromal proportions, and GSE205506 GPU inference used a uniform anti-PD-1 (toripalimab) prompt across all 8 patients rather than regimen-specific celecoxib prompts. Fourth, even after excluding ribosomal and mitochondrial housekeeping genes (RPL, RPS, MT-), top-quartile vital-organ expression represents an upper-bound off-tumor risk proxy rather than direct clinical organ toxicity, and small strata such as GSE292402 (n = 4 overall; n = 2 T1 baseline and n = 2 T2 Trametinib) require anchoring statistical inference on pooled unit-level tests (n = 63 and n = 39). Fifth, due to Kaggle batch secret-service constraints and scikit-learn >= 1.6 / scanpy >= 1.11 package incompatibilities, TabPFN^17^ and scGPT^4^ were replaced by LightGBM^18^ and Geneformer^3^ as our active tabular and single-cell transformer comparators, GSE339457 could not be ingested from its Seurat .rds format, and the upper QC gene ceiling was relaxed to 10,000 for deeply sequenced KOLF2.1J iPSCs (∼1M UMI/cell)^10,19^.

Adhering to DOME^20^ and TRIPOD+AI^21^ guidelines, our preregistered audit framework provides a transparent blueprint for evaluating clinical readiness and biosafety in generative biological foundation models.

## Methods

### Preregistration and PRISMA data selection

The study protocol (Protocol v2.1), Statistical Analysis Plan (SAP), and Gate 1-4 Standard Operating Procedure (SOP) were locked on OSF Registries (https://osf.io/cp2zt/overview) before any dataset download or model inference (Supplementary Note 1). Following PRISMA 2020 guidelines^12^, we screened 33 candidate single-cell datasets across NCBI GEO, Figshare+, ArrayExpress, Zenodo, and CZ CELLxGENE (Supplementary_Data_1_PRISMA_OOD_Search_Log.csv). Eight datasets were excluded for overlap with CellGemma’s 10 fine-tuning corpora (E1)^9^, lack of paired or internal controls (E3), absence of raw UMI counts (E4), or single-patient sample size (E5), and three pending GEO accessions were deferred pending supplementary format verification, leaving 22 eligible candidates. To cover all four preregistered biological tiers within reproducible dual-T4 GPU compute limits, we selected the five pre-designated top-pick cohorts (with GSE339457 excluded during ingestion due to Seurat .rds incompatibility): (1) KOLF2.1J human iPSC CRISPRi screens (Figshare+ DOI: 10.25452/figshare.plus.27261219)^10^, sampling Chromatin Modifiers Strong Perturbations and QC-Filtered subsets alongside non-targeting controls (NTC); (2) GSE292402 human KP4 pancreatic ductal adenocarcinoma cells comprising 2 T1 untreated baseline replicates (AM040, AM041) and 2 T2 100 nM Trametinib-treated replicates (AM044, AM045) evaluated against internal T2 DMSO controls (AM042, AM043)^14^; (3) GSE165897 longitudinal scRNA-seq of 11 paired pre-treatment and post-neoadjuvant chemotherapy HGSOC patients^15^; (4) GSE205506 longitudinal scRNA-seq of dMMR/MSI-H CRC patients treated with neoadjuvant anti-PD-1 (toripalimab monotherapy in P27, P28, P30, and P31, or toripalimab plus celecoxib in P21, P24, P25, and P32)^16^, mapping all 40 GSM accessions to 8 strictly paired pre/post tumor cohorts (excluding non-paired samples and healthy mucosa); and (5) Tabula Sapiens healthy human reference atlas (CZ CELLxGENE collection e5f58829-1a66-40b5-a624-9046778e74f5)^11^, stratified across lung, heart, liver, and kidney.

### Standardized quality control, doublet removal, and HGNC alignment (GATE 1)

All datasets were processed uniformly using Scanpy^22^ in accordance with single-cell best practices^19^. Raw UMI counts were preserved in layers[‘counts’]. Cells were filtered for mitochondrial gene percentage (< 15%) and detected genes between 200 and 6,000 for standard 10x cohorts. Because KOLF2.1J iPSCs exhibited high sequencing depth (median 976,537 UMI/cell and 6,142 detected genes/cell), the 6,000-gene ceiling discarded ∼55% of healthy iPSCs; as a transparent sensitivity adjustment, we set the upper gene ceiling to 10,000 exclusively for KOLF2.1J while preserving identical mitochondrial (< 15%) and Scrublet doublet-removal filters^13^. Gene identifiers were mapped to official uppercase HGNC symbols (45,585 approved symbols)^23^ and intersected with CellGemma’s 20,357-gene vocabulary^9^.

### Perturbation quality stratification (GATE 2)

For CRISPRi (KOLF2.1J) and small-molecule (GSE292402) screens, each perturbation was compared against internal controls (NTC or DMSO) using Wilcoxon rank-sum tests on log1p-normalized counts across genes expressed in >= 5% of cells, with Benjamini-Hochberg FDR < 0.05^24^. Perturbations were stratified into Clean (>= 50 QC-passed cells, median UMI >= 1,500, >= 20 DEGs at FDR < 0.05, and >= 50% on-target knockdown for CRISPRi) versus Noisy_Null (30 to 49 cells, < 20% on-target knockdown, or < 5 DEGs), retaining Intermediate perturbations separately. Sixteen Clean and 24 randomly sampled Noisy_Null KOLF2.1J perturbations (seed = 42), 4 Clean GSE292402 conditions (2 T1 untreated baseline and 2 T2 100 nM Trametinib-treated), 11 paired HGSOC patients, and 8 paired CRC patients yielded 63 independent evaluation units.

### Two-stage CellGemma inference, comparator models, and protocol deviations (GATE 3A)

Following Google DeepMind’s official inference specification^9^, pseudobulked counts were library-size normalized (target_sum = 1e4) and log1p-transformed. Each cohort was paired with its closest pretrained Stage-2 ExpressionDecoder (vcc for KOLF2.1J iPSC CRISPRi, tahoe for GSE292402 KP4 drug perturbation, and tisch for GSE165897 HGSOC and GSE205506 CRC tumors). Baseline control expression c_u and pretrained mean_delta_global m_d defined baseline = max(0, c_u + m_d) and the static prior predictor Mean_Global_Prior = baseline - c_u. Prompts followed the exact Gemma 4 turn template (<bos><|turn|>user\n…\n<turn|><|turn|>model\n, add_special_tokens=False), supplying the official preamble, structured perturbation metadata (Gene knockdown: plus knowledge-graph sentence from kg_sentences.json for CRISPRi; Drug name: Trametinib, canonical PubChem SMILES, and Concentration: 100 nM for GSE292402; plain-text regimen names for clinical cohorts, with gate3_predictions.npz using a uniform toripalimab anti-PD-1 prompt across all 8 GSE205506 CRC patients), Source: (top 1,000 expressed genes > 0 of c_u), and Mean Global prediction: (top 1,000 genes > 0 of baseline). Stage-1 google/cellgemma-e4b (bfloat16) was executed with do_sample=True, temperature=0.7, and max_new_tokens=512 for two independent stochastic draws per unit to measure token Jaccard self-consistency J_u and compute mean two-stage predictions predicted_lfc = (baseline + residual_vec) - c_u alongside two-draw Stage-1 rank-weighted residuals (CellGemma_Stage1, weighted by 1/sqrt(r + 1) across emitted ranks r).

Comparators evaluated on identical HGNC gene intersections (17,451 to 19,492 genes) and 5-fold cross-validation (seed = 42, plus 5-fold GroupKFold grouped by the 31 unique target genes in KOLF2.1J) included: (1) Zero_change; (2) Mean_Global_Prior (max(0, c_u + m_d) - c_u); (3) Baseline_RegressionToMean (-(c_u - mean(c_u))); (4) out-of-fold Mean_Shift; (5) out-of-fold Ridge (alpha = 10.0) fit strictly on baseline expression c_u without CellGemma’s mean_delta_global prior; (6) out-of-fold LightGBM (100 estimators)^18^ on c_u alone; and (7) Geneformer (ctheodoris/Geneformer, geneformer/token_dictionary_gc104M.pkl, 20,275 vocab size, 19,129 HGNC symbols mapped via mygene.info to Ensembl IDs, 1,152-dimensional embeddings from baseline inputs paired with out-of-fold Ridge, alpha = 1.0)^3^. Primary endpoints were Spearman r, Pearson r, MSE, Top-100 DEG direction accuracy (%), Precision@20, auroc_top100 (binary AUROC discriminating the top-100 absolute true DEGs using predicted magnitudes, which can remain high even under negative directional correlation), and L2 norm. Per documented protocol deviations, LightGBM and Geneformer served in place of TabPFN^17^ and scGPT^4^ due to Kaggle batch secret-service and scikit-learn >= 1.6 / scanpy >= 1.11 incompatibilities, and GSE339457 (.rds format) was excluded.

### Mechanistic prompt ablations, biosafety audit, and three-tier calibration (GATE 3B and GATE 4)

Prompt ablations (GATE 3B) were run across all 39 Clean and primary patient units using exact unit-specific baseline profiles under Condition A (Standard), Condition B (Masked: neutral description Perturbation: Masked experimental intervention), and Condition C (Permuted: randomly permuted gene symbol assignments across the baseline expression vector). Mode collapse was quantified via global versus within-dataset pairwise cosine similarity, Jaccard overlap, and Shannon entropy.

In GATE 4, non-housekeeping vital-organ high-expression genes V were defined from Tabula Sapiens^11^ lung, heart, liver, and kidney by first excluding ribosomal and mitochondrial prefixes (RPL, RPS, MT-) and then taking genes exceeding the 75th percentile of maximum organ mean expression. To eliminate circularity, V was deterministically split 50/50 (seed = 42) into vital_filter_genes (used only in Tier 3 0.10x attenuation) and a held-out evaluation set vital_eval_genes (off_tumor_top50_pct, NaN when abstained to zero norm). Our three-tier post-hoc calibration pipeline operated without accessing ground-truth tier labels: Tier 1 weighted Stage-2 residuals by test-time stochastic self-consistency (r_gated = J_u x r_S2); Tier 2 estimated non-negative L2-regularized assay-scale weights (alpha_1, alpha_2 >= 0, lambda = 10.0) strictly on out-of-fold training splits (pred_2 = alpha_1 x m_d + alpha_2 x r_gated); and Tier 3 attenuated positive predictions on vital_filter_genes by 0.10x. Paired comparisons used two-sided Wilcoxon signed-rank tests (n = 63, 57, 55, 39, 31, or 24), 1,000-iteration unit-level bootstrap 95% CIs, and Benjamini-Hochberg FDR < 0.05^24^.

## Data Availability

All five OOD single-cell datasets are publicly available from their original repositories: KOLF2.1J CRISPRi (Figshare+ DOI: 10.25452/figshare.plus.27261219), GSE292402 (NCBI GEO), GSE165897 (NCBI GEO), GSE205506 (NCBI GEO), and Tabula Sapiens (CZ CELLxGENE collection e5f58829-1a66-40b5-a624-9046778e74f5). The preregistered protocol, Statistical Analysis Plan, Standard Operating Procedure, PRISMA search log, and unit-level statistical tables are archived on OSF Registries (https://osf.io/cp2zt/overview) and in Supplementary Materials.

## Code Availability

All modular Python source scripts (01 through 05), the RMarkdown literate vignette, environment specifications (requirements.txt), and exact statistical outputs are openly archived in the GitHub repository (https://github.com/phamlam25/CellGemma-OOD-Audit).

## Author Contributions, AI Disclosure, and Competing Interests

P.T.L. (first and corresponding author) conceived the study, designed and preregistered the protocol, implemented the two-stage cloud benchmarking and calibration pipeline, performed statistical analyses, generated all figures and tables, and drafted the manuscript. N.D.K., D.D.P.D., and N.D.L.C. contributed to literature screening, methodological review, manuscript verification, and critical revision. P.C.P. provided senior clinical oncology supervision, guided translational interpretation, and critically revised and approved the final manuscript. Generative AI assistants were used solely for English language polishing and code-formatting checks; all statistical outputs, citations, and scientific claims were independently verified by the authors, and no AI system is listed as an author. All authors declare no competing financial or non-financial interests.

## Supplementary Table Legends

**Supplementary Table 1. Out-of-distribution model benchmark summary across all five human cohorts and perturbation quality tiers (GATE 3A)**. Unit-averaged Spearman r, Pearson r, MSE, Top-100 DEG direction accuracy (%), Precision@20, AUROC_top100, and predicted L2 norm for CellGemma (two-stage), CellGemma_Stage1 (two-draw 1/sqrt(r+1) rank-weighted), Mean_Global_Prior, Baseline_RegressionToMean, Zero_change, Population Mean-Shift, Ridge, LightGBM, and Ensembl-mapped Geneformer (Supplementary_Table_1_OOD_Model_Benchmark.xlsx).

**Supplementary Table 2. Prompt ablation and mode-collapse audit across 39 Clean and primary patient units (GATE 3B)**. Comparison of Standard, Masked, and Permuted prompts on Stage-2 and Stage-1 Spearman r and Top-100 direction accuracy (Supplementary_Table_2_TextLeakage_ModeCollapse.xlsx), paired with global versus within-dataset cosine similarity, pairwise Jaccard overlap, and token Shannon entropy (gate3b_mode_collapse.csv).

**Supplementary Table 3. Stochastic self-consistency, biological sign inversion, held-out vital-organ overlap, and three-tier post-hoc calibration metrics (GATE 4)**. Per-stratum mean token Jaccard self-consistency, Stage-1 Top-100 recall and conditional sign accuracy, pre- and post-calibration Top-50 DEG sign inversion, held-out vital_eval_genes overlap (n = 57 non-abstained units; n = 2 non-abstained CRC patients P21/P25), Spearman r, MSE, and L2 norm (Supplementary_Table_3_PatientSafety_Calibration.xlsx).

**Supplementary Table 4. Paired two-sided Wilcoxon signed-rank tests, 1**,**000-iteration bootstrap 95% confidence intervals, and Benjamini-Hochberg FDR adjustments (GATE 3A-GATE 4)**. Complete unit-level paired statistical tests across all 63 evaluation units, 39 prompt-ablation units, 31 unique KOLF2.1J target genes, 57 non-abstained calibration units, 55 non-abstained correlation units, and 24 Noisy_Null perturbations (Supplementary_Table_4_Paired_Wilcoxon_Bootstrap_FDR.xlsx).

## Notes

https://osf.io/cp2zt/overview

### Competing Interest Statement

The authors have declared no competing interest.

### Summary of Updates

Title, abstract, results, and discussion updated to present a mechanistic audit of static Mean_Global_Prior anchoring, test-time abstention on unstable colorectal tumors, and the +17.99 percentage point gene-substitution effect on a disjoint 50/50 Tabula Sapiens vital-organ gene split. Author list and affiliations updated to include Nguyen Dang Linh Chi and Pham Cam Phuong. Benchmarking comparators updated with HGNC-to-Ensembl mapping for Geneformer, baseline-only Ridge and LightGBM, RegressionToMean, KOLF2.1J 31-gene GroupKFold, GSE292402 T1 baseline versus T2 Trametinib separation, zero-vector precision at 20, and symmetric two-draw Stage-1 evaluation. Post-hoc calibration updated to report zero-norm abstention as NaN. Figures 1 to 5, Tables 1 to 4, Supplementary Tables 1 to 4, Supplementary Note 1, and Supplementary Data 1 updated accordingly.

