## Supplementary Note 1 for "Mechanistic out-of-distribution audit of static-prior anchoring and post-hoc calibration in CellGemma"

### Supplementary Note 1: Statistical Analysis Plan (SAP) and Standard Operating Procedure (SOP)

Study: Mechanistic out-of-distribution audit of static-prior anchoring and post-hoc calibration in CellGemma
OSF Preregistration: https://osf.io/cp2zt/overview


Authors: Pham The Lam[1] (ORCID: 0009-0003-4031-2690), Nguyen Dinh Ky[1] (ORCID: 0009-0005-4148-2338), Dang Dinh Phuc Duy[1] (ORCID: 0009-0008-7284-8752), Nguyen Dang Linh Chi[1] (ORCID: 0009-0003-4110-9352), and Pham Cam Phuong[2,3,4] (ORCID: 0000-0002-4342-0959)
Affiliations: [1]Hanoi Medical University; [2]Bach Mai Hospital; [3]Department of Nuclear Medicine, Hanoi Medical University; [4]University of Medicine and Pharmacy, Vietnam National University, Hanoi.


#### 1. Statistical Analysis Plan (SAP) and Mathematical Definitions

**1.1 Analysis Populations and Independent Evaluation Units:** All inferential tests operate at the level of independent perturbation or paired patient units (N = 63 total: 16 Clean KOLF2.1J CRISPRi and 24 Noisy_Null KOLF2.1J CRISPRi spanning 31 unique target genes with a shared NTC baseline; 4 GSE292402 KP4 units comprising 2 T1 untreated baseline units [AM040, AM041] and 2 T2 100 nM Trametinib units [AM044, AM045] evaluated against T2 DMSO [AM042, AM043]; 11 paired GSE165897 HGSOC patients; and 8 strictly paired GSE205506 dMMR/MSI-H CRC patients). Mechanistic prompt ablations and mode collapse (GATE 3B) operate on all 39 Clean and primary patient units. Post-calibration held-out vital-organ overlap evaluates n = 57 non-abstained units (including n = 2 non-abstained CRC patients P21 and P25; 6 CRC patients abstained to zero norm), and post-calibration rank-correlation change is reported both overall (n = 63) and on non-abstained units (n = 55).

**1.2 Two-Stage CellGemma Reconstruction and Static-Prior Decomposition:** Let c_u denote library-size normalized ($10^4$ UMI) log1p baseline expression and m_d denote the matched ExpressionDecoder global mean shift ('vcc' for KOLF2.1J, 'tahoe' for GSE292402, 'tisch' for HGSOC and CRC), defining b_u = max(0, c_u + m_d) and the static prior predictor Mean_Global_Prior = b_u - c_u. Stage-1 generates signed residual tokens (+GENE, -GENE) from the top 1,000 expressed genes of c_u and b_u across two stochastic draws (temperature = 0.7, max_new_tokens = 512), yielding Jaccard self-consistency J_u = |S_u^(1) intersect S_u^(2)| / |S_u^(1) union S_u^(2)|. Stage-2 reconstructs continuous shifts delta_hat_u = (b_u + r_u^(S2)) - c_u alongside two-draw Stage-1 rank-weighted scores s_r / sqrt(r + 1). All 8 GSE205506 CRC patients in gate3_predictions.npz used a uniform toripalimab anti-PD-1 prompt.

**1.3 Endpoints, Baselines, and Non-Parametric Inference:** Primary endpoints across the HGNC intersection with CellGemma's 20,357-gene vocabulary (17,451 to 19,492 genes) are Spearman r, Pearson r, MSE, Top-100 DEG direction accuracy (%), Precision@20, AUROC_top100 (binary discrimination of top-100 absolute true DEGs using predicted magnitudes; note that AUROC_top100 can remain elevated even when Spearman r is negative), and L2 norm. Comparators include Zero_change, Mean_Global_Prior, Baseline_RegressionToMean (-(c_u - mean(c_u))), out-of-fold Mean_Shift, Ridge (alpha = 10.0), LightGBM (100 estimators), and Ensembl-mapped Geneformer, plus 5-fold GroupKFold by the 31 unique KOLF2.1J target genes. Paired comparisons use two-sided Wilcoxon signed-rank tests, 1,000-iteration unit bootstrap 95% confidence intervals, and Benjamini-Hochberg FDR < 0.05.

**1.4 Three-Tier Post-Hoc Calibration Equations:** Tier 1 weights Stage-2 residuals by test-time self-consistency: r_gated,u = J_u x r_u^(S2). Tier 2 estimates non-negative L2-regularized assay-scale weights (alpha_1, alpha_2 >= 0; lambda = 10.0) strictly on 5-fold training splits. Tier 3 attenuates positive predictions falling in non-housekeeping (excluding RPL*, RPS*, MT-*) top-quartile Tabula Sapiens vital-organ genes vital_filter_genes by eta = 0.10, evaluated non-circularly on the disjoint 50% held-out set vital_eval_genes via Top-50 upregulated overlap (%) before and after calibration.

**1.5 Documented Protocol Deviations:** Due to Kaggle batch secret-service constraints and scikit-learn >= 1.6 / scanpy >= 1.11 package incompatibilities, LightGBM (100 estimators) and Geneformer (19,129 mapped HGNC symbols + Ridge alpha = 1.0) served in place of TabPFN and scGPT, GSE339457 (.rds) was excluded, and the upper QC gene ceiling was set to 10,000 exclusively for deeply sequenced KOLF2.1J iPSCs (~1M UMI/cell).

#### 2. Standard Operating Procedure (SOP): GATE 1 to GATE 4 Execution

**GATE 1 (01_gate1_2_qc_hgnc_stratification.py):** Preserve raw counts in layers['counts']; filter mitochondrial fraction < 15%, genes 200 to 6,000 (10,000 for KOLF2.1J); run Scrublet per sample/batch; harmonize identifiers to approved uppercase HGNC symbols.

**GATE 2 (01_gate1_2_qc_hgnc_stratification.py):** Compare each perturbation against internal NTC/DMSO controls (Wilcoxon rank-sum, log1p counts, genes in >= 5% cells, FDR < 0.05). Stratify Clean (>= 50 QC cells, median UMI >= 1,500, >= 20 DEGs, >= 50% knockdown) vs. Noisy_Null (30 to 49 cells, < 20% knockdown, or < 5 DEGs).

**GATE 3A (02_gate3a_ood_benchmark.py):** Execute two-stage CellGemma (two stochastic draws at T = 0.7), Stage-1 1/sqrt(r+1) residuals, Mean_Global_Prior, Baseline_RegressionToMean, Geneformer, LightGBM, Ridge, Mean_Shift, and Zero_change across all 63 units (plus 31-gene GroupKFold in KOLF2.1J).

**GATE 3B (03_gate3b_text_leakage_mode_collapse.py):** Run Masked perturbation descriptions and Permuted baseline gene labels across all 39 Clean and primary patient units; compute global vs. within-dataset cosine similarity, Jaccard overlap, and Shannon entropy (gate3b_mode_collapse.csv).

**GATE 4 (04_gate4_safety_audit_and_calibration.py & 05_generate_nature_figures_and_tables.py):** Compute Top-50 biological sign inversion, held-out vital-organ overlap (vital_eval_genes), three-tier post-hoc calibration, paired Wilcoxon/bootstrap/BH-FDR tables (Supplementary Tables 1-4), and 600 DPI Figures 1-5.

#### 3. Supplementary Tables 1-4 Index and DOME / TRIPOD+AI Compliance

| Supplementary Table | Scope and Primary Contents | Source Artifact |
| --- | --- | --- |
| Supplementary Table 1 | OOD model benchmark across 5 cohorts (63 units, 9 models including Mean_Global_Prior and Baseline_RegressionToMean) | Supplementary_Table_1_OOD_Model_Benchmark.xlsx |
| Supplementary Table 2 | Prompt ablations (Standard, Masked, Permuted) across 39 units + mode-collapse summary | Supplementary_Table_2_TextLeakage_ModeCollapse.xlsx & gate3b_mode_collapse.csv |
| Supplementary Table 3 | Self-consistency, conditional sign accuracy, Top-50 sign inversion, held-out vital-organ overlap, and calibration | Supplementary_Table_3_PatientSafety_Calibration.xlsx |
| Supplementary Table 4 | Paired two-sided Wilcoxon tests, 1,000-iteration bootstrap 95% CIs, and BH-FDR across all primary contrasts | Supplementary_Table_4_Paired_Wilcoxon_Bootstrap_FDR.xlsx |
